# Cellular stress reshapes mitochondrial ribosome footprint abundance and distribution on human mitochondrial transcripts

**DOI:** 10.64898/2026.12.08.772314

**Authors:** Kyung Hwa Kim

## Abstract

Mitochondrial function depends on proteins encoded by both nuclear DNA (nDNA) and mitochondrial DNA (mtDNA), yet how cellular stress affects ribosome footprint abundance and distribution across mitochondrial transcripts remains incompletely understood. Here, we reanalyzed paired RNA sequencing and ribosome profiling (Ribo-seq) datasets from human cells. We prioritized datasets based on the recovery and quality of reads mapping to the mitochondrial genome and selected three stress comparisons for detailed analysis: endoplasmic reticulum (ER) stress, inflammatory stress, and nutrient stress induced by amino acid deprivation. Within the mitochondrial genome, RNA sequencing reads mapped primarily to coding sequences, whereas Ribo-seq reads mapped predominantly to ribosomal RNA regions. The largest stress-associated changes in Ribo-seq coverage occurred in *MT-RNR2*, the gene encoding mitochondrial 16S ribosomal RNA. In mitochondrial mRNAs, footprint abundance and distribution along coding sequences varied by gene and stress condition. Oxidative phosphorylation (OXPHOS) genes encoded by the two genomes differed most under nutrient stress. Estimated translation efficiency increased for all 13 mtDNA-encoded OXPHOS genes and decreased for most of their nDNA-encoded counterparts. Together, these findings show how cellular stress reshapes mitochondrial footprint profiles and provide a basis for investigating mitonuclear translational coordination.

**Article summary:** Mitochondrial function depends on proteins encoded by the nuclear and mitochondrial genomes. This study reanalyzed paired RNA sequencing and ribosome profiling data from stressed human cells. The largest change in mitochondrial ribosome profiling coverage occurred in *MT-RNR2*, which encodes mitochondrial 16S ribosomal RNA. In mitochondrial mRNAs, footprint abundance and distribution varied by gene and stress condition. Under nutrient stress induced by amino acid deprivation, estimated translation efficiency increased for all 13 mitochondrially encoded oxidative phosphorylation genes. It decreased for most of their nuclear counterparts. These findings show how cellular stress reshapes mitochondrial footprint profiles.

## Introduction

Mitochondrial function relies on dual-genome expression from nuclear DNA (nDNA) and mitochondrial DNA (mtDNA) (Rath et al. 2021). While nDNA encodes the vast majority of mitochondrial proteins, mtDNA encodes 13 subunits of the oxidative phosphorylation (OXPHOS) system. Synthesized by mitoribosomes, these organellar subunits co-assemble with nDNA-encoded partners into functional OXPHOS complexes (Lavdovskaia et al. 2024; Kremer and Rehling 2024). Ribosome profiling (Ribo-seq) in human cells has shown that the average synthesis rates of subunits from the two genomes are balanced across OXPHOS complexes (Soto et al. 2022). This coordination may be particularly important during cellular stress, when cytosolic and mitochondrial protein synthesis can respond differently to changing conditions (Schneider et al. 2020; Johnson et al. 2014).

Indeed, cellular stress can alter cytosolic and mitochondrial protein synthesis in different ways. For example, endoplasmic reticulum (ER) stress attenuates the translation of nuclear transcripts encoding mitochondrial ribosomal proteins without a detectable decrease in mitochondrial protein synthesis (Schneider et al. 2020). During prolonged amino acid deprivation, metabolic labeling has demonstrated increased mitochondrial protein synthesis in human cells. Under the same conditions, the abundance of the mtDNA-encoded OXPHOS subunit ND1 increased, whereas that of the examined nuclear-encoded OXPHOS proteins did not (Johnson et al. 2014). Inflammatory stimulation also selectively regulates the translation of individual transcripts in macrophages (Schott et al. 2014). Together, these observations indicate that translational responses depend on the type of stress and raise the question of how nuclear- and mtDNA-encoded OXPHOS genes respond across different stress contexts.

Ribo-seq maps ribosome-protected RNA fragments (RPFs) across coding sequences, providing a transcriptome-wide measure of ribosome occupancy at nucleotide resolution (Ingolia et al. 2009; Li et al. 2023). Integration with RNA sequencing (RNA-seq) enables changes in RPF abundance to be assessed relative to changes in transcript abundance, yielding gene-level estimates of differential translation efficiency (TE) (Xiao et al. 2016; Li et al. 2022). Because ribosome occupancy reflects both ribosome recruitment and progression, changes in elongation can affect the abundance and distribution of RPFs along a transcript (Riba et al. 2019; Lin et al. 2020; Schuller et al. 2017). Positional profiling complements gene-level analysis by revealing where footprint occupancy changes along coding sequences, providing critical insight into the spatial organization of translation under cellular stress.

Here, we reanalyzed published human whole-cell RNA-seq and Ribo-seq datasets to investigate mitochondrial responses to cellular stress. Beyond annotated protein-coding regions, mitochondrial Ribo-seq reads were predominantly recovered from rRNA loci, with the largest stress-associated coverage changes occurring within *MT-RNR2.* Our positional profiling further revealed stress-dependent redistribution of footprints within mitochondrial coding sequences. Interestingly, under nutrient stress, mtDNA-encoded OXPHOS genes showed increased translation efficiency despite little change in median RNA abundance. In contrast, translation efficiency generally decreased among nDNA-encoded OXPHOS genes and cytosolic ribosomal protein genes. Together, these findings reveal how cellular stress reshapes mitochondrial footprint profiles and provide a basis for investigating the coordination of gene expression between the two genomes.

## Materials and methods

### Public datasets and study selection

We searched the Sequence Read Archive (SRA) and RPFdb for publicly available human studies with RNA-seq and Ribo-seq data from stress and control conditions (Xie et al. 2016). Search terms covered nutrient deprivation, mTOR inhibition, endoplasmic reticulum (ER) stress, integrated stress responses, oxidative and mitochondrial stress, hypoxia, DNA damage, infection, and inflammatory signaling.

The keyword search identified 50 candidate studies, of which 23 were prioritized for review. We also identified studies by manual curation. We checked the availability of both assays, the experimental conditions, and the sample annotations. Developmental, differentiation, and overexpression designs were excluded.

The initial set comprised 19 stress–control comparisons from 17 studies, with 200 comparison–run entries representing 196 distinct sequencing runs. The manifest linked study, sample, experiment, and run accessions to assay, condition, and replicate (Table S1).

### Genome alignment and run-level quality assessment

For the initial genome-wide analysis, we inspected terminal sequence motifs and study records to determine which reads required preprocessing. Reads were aligned to the GRCh38 primary assembly, including the mitochondrial chromosome (chrM), using STAR v2.7.11b and GENCODE v49 annotations (Dobin et al. 2013; Mudge et al. 2025). Alignments were coordinate-sorted and indexed.

Before SILVA filtering and mitochondrial remapping, we assessed total, unique, and chrM primary alignment counts, the percentage of length-assessed Ribo-seq reads measuring 25–45 nt, and overlap with nuclear rRNA and tRNA intervals. Unmapped, secondary, and supplementary records were excluded. Unique primary alignments had a mapping quality of 255. BEDTools v2.31.1 was used to count each alignment overlapping the nuclear rRNA/tRNA annotation once, with all mapped primary alignments as the denominator (Quinlan and Hall 2010).

We retained 12 comparisons from 11 studies after reviewing read quality and yield, availability of both assays and suitable controls, and the number and type of replicates. Comparisons that were not retained could meet the technical QC criteria but differ in study design.

Nine comparisons from eight studies, comprising 106 distinct runs, formed the primary nuclear analysis (Table S2). Two RNA-seq and two Ribo-seq control runs were shared by the PC3 rapamycin and PP242 comparisons. Three curated comparisons were considered separately because replication was limited: serum deprivation had one library per assay and condition after pooling, rocaglamide A had one treated library per assay after control-set correction, and the 2-h tunicamycin comparison consisted of technical replicates (Reich et al. 2020).

### Genome-wide differential translation

Protein-coding genes were defined on canonical chromosomes using GENCODE v49. Non-polyadenylated loci, including canonical replication-dependent histone genes, were excluded. For RNA-seq, exonic intervals were merged across transcripts of each gene. For Ribo-seq, the first 15 and last five codons of each transcript coding sequence (CDS) were excluded before the remaining CDS intervals were merged. Uniquely mapped primary alignments were assigned to genes with featureCounts (Liao et al. 2014).

For each comparison, RNA-seq and ribosome-protected fragment (RPF) counts were fitted jointly with a gene-wise negative binomial model in DESeq2 (Love et al. 2014). The model included assay, condition, and their interaction, with RNA-seq and control as reference levels. Size factors were estimated using the poscounts method. The interaction coefficient (ΔTE) was the RPF log₂ fold change (stress/control) minus the RNA log₂ fold change. Technical runs from the same assay-specific SRA experiment were summed before fitting the 1-h and 2-h tunicamycin comparisons.

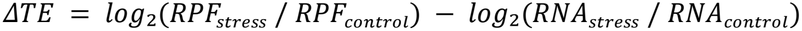

### Nuclear MitoCarta gene-set comparison

Human MitoCarta3.0 entries were matched to measured nuclear protein-coding genes using current GENCODE v49 symbols or Ensembl identifiers (Rath et al. 2021). An unambiguous exact symbol match took priority over a unique inventory identifier. Alternative identifiers corresponding to a MitoCarta entry were excluded from the background.

Within each comparison, we subtracted the median ΔTE of other nuclear protein-coding genes from that of nuclear MitoCarta genes. All finite estimates were eligible regardless of adjusted P value. We repeated the comparison using genes measured in all nine contrasts. For abundance matching, we stratified genes by DESeq2 baseMean decile and weighted background genes within each decile by the ratio of MitoCarta to background genes before calculating the background median (Table S3).

### Selection of datasets for mitochondrial analysis

We selected three comparisons for mitochondrial profiling: ER stress in HEK293T cells treated with tunicamycin for 1 h (SRP053402; Sidrauski et al. 2015), inflammatory stress in THP-1-derived macrophages stimulated with lipopolysaccharide (LPS) for 3 h (SRP386079; Ansari et al. 2022), and nutrient stress in HepG2 cells incubated for 2 h in glucose-supplemented Hanks’ balanced salt solution lacking amino acids and growth factors (SRP530258; González et al. 2025). Each was compared with its control from the same study. HepG2 Ribo-seq samples were collected at the start of the run-off experiment, with harringtonine and cycloheximide applied immediately in succession before collection (González et al. 2025).

Selection emphasized mitochondrial read recovery alongside overall alignment yield, RPF length distributions, nuclear rRNA/tRNA overlap, and the precision of genome-wide assay-by-condition estimates. We assessed precision using the median standard error of the gene-level interaction estimates. The six other primary comparisons had passed the initial run-level QC.

The selected comparisons comprised 46 sequencing runs (22 RNA-seq and 24 Ribo-seq). Pooling technical runs by assay, condition, and SRA experiment yielded 38 libraries. Each condition contributed two libraries per assay for ER stress, four RNA-seq and five Ribo-seq libraries for inflammatory stress, and three libraries per assay for nutrient stress (Table S4).

### Read preprocessing, rRNA filtering and mitochondrial remapping

We reprocessed raw reads using study metadata, terminal sequence motifs, and run-level length profiles. Where adapter trimming was indicated, Cutadapt v5.2 used a minimum overlap of 6 nt and a minimum retained read length of 18 nt (Martin 2011). Terminal Ns were removed where present. After checking read lengths and terminal 15-nt motifs, we removed residual full-length reads where a peak remained at the nominal sequencing length or at the length shifted by terminal-N trimming.

ER stress Ribo-seq reads underwent 3′ adapter trimming. Inflammatory stress Ribo-seq reads underwent terminal-N correction and residual full-length read removal. RNA-seq reads from these two studies required no additional trimming. Nutrient stress Ribo-seq reads underwent 3′ adapter and poly(A) trimming followed by removal of residual full-length reads. RNA-seq reads from the same study underwent poly(A/T) trimming. We applied no fixed narrow RPF length window before remapping (Table S4).

Reads were screened against the SILVA 138.2 small- and large-subunit Ref NR99 rRNA reference using Bowtie2 in very-sensitive local mode (Langmead and Salzberg 2012; Quast et al. 2013). Reads unaligned to SILVA were retained, keeping unaligned paired-end RNA-seq mates together. Retained reads were remapped to GRCh38 with STAR v2.7.11b. The resulting BAM files were coordinate-sorted and indexed.

### Mitochondrial alignment composition and coverage

We extracted mapped primary chrM alignments after SILVA filtering and remapping, including primary alignments from multimapping reads. Each aligned RNA-seq mate counted as one alignment record. Heavy- and light-strand fractions were calculated by alignment orientation.

The chrM annotation was partitioned into 55 nonoverlapping intervals covering protein-coding genes, rRNAs, tRNAs, the control region, and intergenic sequence. Feature classes were assigned from CIGAR-derived aligned blocks, with one contribution per record. Coding and rRNA alignments were also assigned to individual annotated genes. Strand and feature fractions used all primary chrM alignments in the run as the denominator. Medians were calculated across runs within each study, assay, and condition.

For coverage before P-site assignment, aligned RPF bases were counted at each chrM position by strand, including positions with zero coverage. Technical runs from the same library were pooled by summing depth and genome-wide primary RPF alignments. Within each library, depth was averaged per base in consecutive 100-bp bins starting at chrM position 1 (69 bp in the final bin) and scaled per million genome-wide primary RPF alignments. Stress-minus-control differences were calculated from equally weighted library means.

### Differential analysis of mitochondrial features

We fit the joint DESeq2 model within each study to 15 mitochondrial features: 13 protein-coding genes and two rRNA loci (*MT-RNR1* and *MT-RNR2*). Feature counts and primary chrM alignment totals were summed across technical runs before model fitting.

Each library’s size factor was its primary chrM alignment count divided by the geometric mean of those counts across libraries in the study. The interaction measured RNA-adjusted footprint changes for protein-coding genes and relative RPF-to-RNA changes at the two rRNA loci. Interaction coefficients were tested with two-sided Wald tests and adjusted across the 15 features within each study using the Benjamini–Hochberg procedure. The model used untransformed counts. Abundance plots used log₂(normalized count + 1).

### Comparison of nuclear and mitochondrial OXPHOS transcripts

OXPHOS genes were identified from the MitoPathways3.0 complex I–V subunit lists (Rath et al. 2021). We excluded *ATP5IF1* and *COX7A2L* from the primary subunit set. Technical runs were pooled by assay-specific SRA experiment in the genome-wide count matrices. The cross-genome comparison included 75 nuclear and 13 mtDNA genes from complexes I, III, IV, and V with finite estimates in all three studies.

Within each comparison, the normalization reference comprised nuclear protein-coding genes outside the OXPHOS set with nonzero total counts in every assay–condition group. We estimated a poscounts size factor for each library, processing RNA-seq and Ribo-seq separately with the same reference gene set. Each library’s factor was then applied to counts from both genomes in the joint model. We summarized gene-level estimates by genomic origin and complex using medians. Gene-wise Wald P values for the interaction were adjusted genome-wide using the Benjamini–Hochberg procedure.

For nuclear P-site assignment, representative GENCODE v49 CDS models were selected using MANE Select followed by APPRIS principal 1. Candidates with different CDS structures were excluded. Alignments had to be unique primary records (MAPQ 255 and NH = 1 where available) compatible with the selected transcript. Offsets were estimated from the aligned molecular 5′ end using start-codon profiles, separately by library, aligned length (25–45 nt), and clipping class. Calibration required ≥50 start-spanning reads from ≥10 genes, a unique modal offset supported by ≥3 genes, and a modal fraction ≥0.15. Validation on a separate gene set required ≥200 reads, a frame-0 fraction ≥0.45, and a margin ≥0.05 over the other frames. Only classes meeting these criteria were used.

Structural models used PDB 5XTH for complexes I, III, and IV, 8GS8 for complex II, and 8H9S for ATP synthase (Guo et al. 2017; Du et al. 2023; Lai et al. 2023).

### Calibration and assignment of mitochondrial P-sites

Mitochondrial P-site offsets were estimated from primary chrM Ribo-seq alignments spanning annotated CDS stop boundaries. For alignments with a reference span of 18–45 nt, we measured the distance between the aligned molecular 3′ end and the stop boundary in the coding direction.

Candidate offsets were grouped by study, query length, aligned reference span, and CIGAR class. The modal distance was evaluated using stop-spanning read counts, modal support, agreement among library and condition modes, and molecular 3′ soft clipping. Calibration used alignments with a single unclipped CIGAR M block. Selected soft-clipped alignments with a single M block and no indels were also eligible for assignment.

The accepted set comprised 33 study-specific classes: 12 for ER stress, 13 for inflammatory stress, and eight for nutrient stress. The nutrient stress set contained four core and four additional classes. Each accepted alignment contributed one P-site. We subtracted the class-specific offset from the last aligned reference base on the forward strand and added it to the first aligned reference base on the reverse strand (Table S5).

### Within-CDS P-site distributions

Technical runs were pooled by library. P-sites were counted on the annotated coding strand, excluding positions shared by overlapping CDSs. A gene required ≥20 eligible CDS P-sites in every library of a comparison. Relative P-site density was calculated in 20 equal bins along the annotated CDS. Polarity was the P-site-weighted mean CDS position scaled from −1 at the start to +1 at the end. Start and end fractions used the first and last 30 nt, respectively, with the eligible full-CDS count as the denominator. Stress-minus-control differences used equally weighted library means. For the cross-genome positional analysis, we applied the same density and polarity definitions to the 72 nuclear and ten mtDNA OXPHOS genes meeting the count criterion in every library of all three comparisons (Tables S6 and S7).

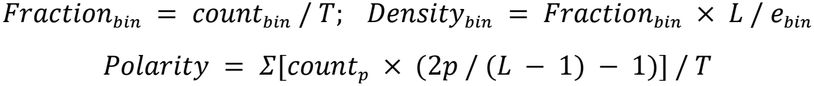

Here T is the total eligible CDS P-site count, L is the annotated CDS length, e denotes the number of eligible bases in a bin, and p is the zero-based CDS position.

### Start-aligned mitochondrial P-site profiles

We calculated codon fractions for codons 3–9 in seven shared mitochondrial genes, using eligible full-CDS assignments within each gene and library as the denominator. Fractions were averaged across genes and then across libraries within each condition. For nucleotide profiles across positions 51–150, the denominator included eligible P-sites from nucleotide 51 to the CDS end. Genes required ≥20 eligible assignments from nucleotide 51 to the CDS end in every library of the comparison, yielding 13, 12, and nine genes for ER, inflammatory, and nutrient stress, respectively.

Gene-resolved profiles covered the first 75 codons of the ten mitochondrial genes that met the full-CDS count criterion in every library across the three comparisons. Codon fractions were calculated relative to eligible full-CDS assignments and summarized as stress minus control in percentage points. Codons containing ineligible bases were masked. No positional smoothing was applied.

### Gene-group analysis under nutrient stress

For the HepG2 nutrient stress comparison, we summarized genome-wide RNA and RPF fold changes and ΔTE for five groups: mtDNA-encoded OXPHOS genes, nuclear OXPHOS genes, mitoribosomal protein genes, cytosolic ribosomal protein genes, and all measured nuclear protein-coding genes. Genes required nonzero aggregate counts in both assays and finite estimates. This analysis used the genome-wide poscounts model. We reported gene-wise estimates and group medians; the all-nuclear group included the nuclear groups also summarized separately.

### Use of generative AI

ChatGPT (OpenAI, GPT-6) assisted with manuscript language editing and with parts of the analysis and plotting code. The author reviewed the output and takes responsibility for the manuscript.

## Results

### Stress-associated Ribo-seq coverage changes peak within *MT-RNR2*

To systematically evaluate mitochondrial gene expression under cellular stress, we screened candidate stress–control comparisons with paired whole-cell RNA sequencing and ribosome profiling datasets (Fig. 1a,b; Table S1). Following review of quality, study design, and replication, nine comparisons from eight studies were retained for the primary analysis (Fig. 1b; Table S2). To assess whether nuclear-encoded mitochondrial proteins undergo a unified translational response, we compared the median change in translation efficiency (ΔTE) of nuclear genes listed in MitoCarta3.0 (Rath et al. 2021) with that of other nuclear protein-coding genes. Across these comparisons, the difference in medians varied in both direction and magnitude (Table S3). This variation indicated that the RNA-adjusted footprint response of nuclear-encoded mitochondrial genes differed among the comparisons, providing a context for examining mitochondrial footprints directly.

**Figure 1.**
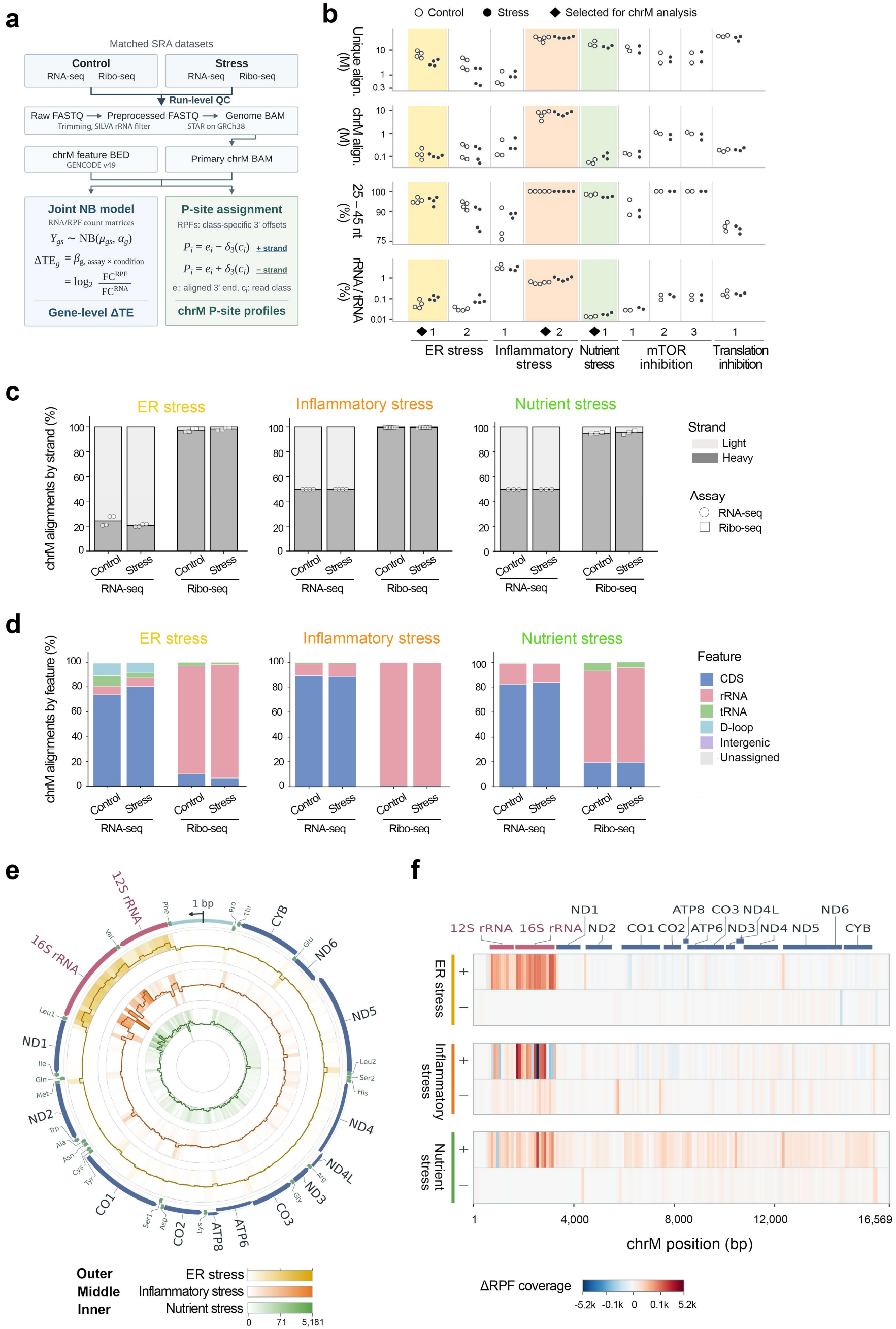
Mitochondrial RNA-seq and Ribo-seq profiles under cellular stress. (a) Workflow for reanalyzing matched whole-cell RNA-seq and Ribo-seq datasets. A joint negative binomial model estimates the change in ribosome-protected fragment (RPF) abundance relative to RNA abundance (ΔTE) from the assay-by-condition interaction. For positional profiling, mitochondrial P-sites are assigned using offsets from the aligned 3′ end for classes defined by query length, aligned span, and clipping status. (b) Run-level Ribo-seq quality metrics used to assess candidate datasets before mitochondrial remapping. Tracks show unique primary alignments, primary chrM alignments, the percentage of length-assessed RPFs measuring 25–45 nt, and the percentage of primary alignments overlapping nuclear rRNA or tRNA. Open and filled circles indicate control and stress runs. Shading and diamonds indicate the three selected comparisons. Numbered comparisons are tunicamycin and thapsigargin (ER stress), IL-1β and LPS (inflammatory stress), amino acid deprivation (nutrient stress), rapamycin in stem cell-derived neuronal cultures, rapamycin and PP242 in PC3 cells (mTOR inhibition), and hippuristanol (translation inhibition). The shared PC3 control runs are shown for both treatments (Table S2). (c, d) Strand and feature composition of primary chrM alignments after remapping. Bars show median run-level percentages within each assay and condition. In (c), circles and squares show individual RNA-seq and Ribo-seq runs, respectively. CDS, coding sequence. (e, f) Stress-minus-control differences in RPF coverage before P-site assignment, calculated from library means of per-base coverage in 100-bp bins and normalized per million genome-wide primary RPF alignments. The circular map (e) sums the strands and shows ER, inflammatory, and nutrient stress from outer to inner track. Coverage gains extend outward and losses inward. The heatmap (f) separates positive and negative strands. Red and blue denote gains and losses, respectively. Color intensity in (e, f) uses a logarithmic scale for change magnitude. Alt text: The workflow shows gene-level modeling and mitochondrial P-site assignment, and quality-control plots identify three stress comparisons selected for mitochondrial profiling. RNA-seq alignments map mainly to mitochondrial coding regions and Ribo-seq alignments mainly to rRNA loci. Coverage changes peak in the mitochondrial 16S rRNA locus, with opposite changes in the same interval under inflammatory and nutrient stress.

Here, we implemented two complementary analytical strategies to capture both quantitative and spatial changes in mitochondrial footprints across these stress contexts (Fig. 1a). First, a joint negative binomial model estimated the assay-by-condition interaction, representing the change in translation efficiency as the difference between Ribo-seq and RNA-seq log₂ fold changes. Second, to examine footprint redistribution along coding sequences, mitochondrial P-sites were assigned using offsets calibrated from the aligned 3′ end for read classes defined by query length, aligned span, and CIGAR clipping status (Fig. 1a; Tables S4 and S5).

For mitochondrial profiling, we applied a multi-criterion screening process to identify comparisons suitable for detailed analysis. Screening considered mitochondrial read recovery, footprint length distributions, nuclear rRNA and tRNA overlap, and the precision of gene-level estimates (Fig. 1b; Tables S1, S2, and S4). This process yielded three comparisons: tunicamycin-treated HEK293T cells (endoplasmic reticulum stress), LPS-stimulated THP-1-derived macrophages (inflammatory stress), and amino acid-deprived HepG2 cells (nutrient stress).

After rRNA filtering and remapping, we examined the strand and feature distributions of mitochondrial reads in the three selected comparisons. Ribo-seq alignments showed a strong heavy-strand bias, with 93.9–99.7% of primary chrM alignments mapping to this strand (Fig. 1c). The distribution across mitochondrial features differed between assays: most RNA-seq reads mapped to protein-coding sequences (73.7–89.0%), whereas most Ribo-seq reads mapped to the mitochondrial rRNA loci *MT-RNR1* and *MT-RNR2* (73.4–99.1%; Fig. 1d). Thus, mitochondrial Ribo-seq reads mapped predominantly to rRNA regions, with a smaller proportion mapping to coding sequences.

We next examined how Ribo-seq read coverage changed across the mitochondrial genome under each stress condition. The largest absolute coverage changes occurred within *MT-RNR2*, which encodes 16S rRNA, in all three comparisons (Fig. 1e,f). The patterns differed among stresses: coverage decreased under inflammatory stress but increased under nutrient stress within the same 100-bp interval, whereas the largest increase under ER stress occurred farther downstream in the locus. Together, our results show that stress-associated coverage changes were prominent within the mitochondrial rRNA region, with their direction and location varying across the three comparisons.

### Stress alters footprint abundance and distribution across mitochondrial coding genes

To examine how mitochondrial coding genes respond to cellular stress, we compared RNA and RPF abundance across the 13 mtDNA-encoded OXPHOS genes (Fig. 2a). The direction and magnitude of the RPF response varied across genes and stress conditions. Interestingly, ER and inflammatory stress showed broadly opposing RPF responses: abundance decreased across mitochondrial coding genes under ER stress but increased for most genes under inflammatory stress. Among these changes, only *MT-ND6* showed a significant positive ΔTE in the inflammatory comparison. Notably, nutrient stress produced a distinct pattern, with significant positive ΔTE for *MT-ND4L* and *MT-CO2*, whose RPF abundance increased despite decreased RNA abundance.

**Figure 2.**
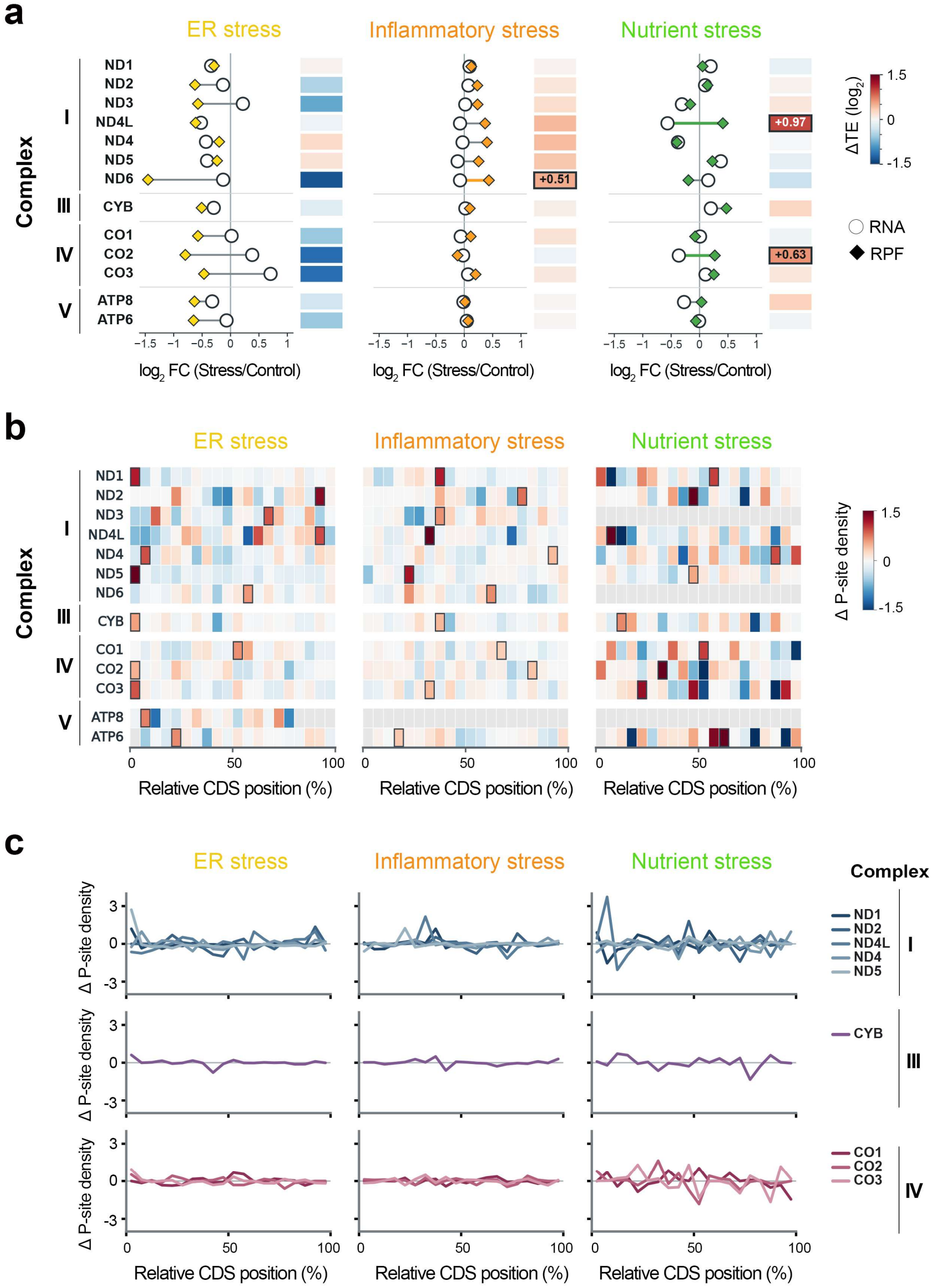
Ribosome footprint abundance and distribution in mitochondrial coding genes. (a) RNA (open circles) and ribosome-protected fragment (RPF; filled diamonds) log₂ fold changes (stress/control) for 13 mitochondrial coding genes grouped by OXPHOS complex. Heatmaps show ΔTE, the RPF minus RNA log₂ fold change. Library size factors were based on primary chrM alignment totals within each comparison. Boxes mark interactions with adjusted P < 0.05 (Benjamini–Hochberg across 15 mitochondrial features within each comparison). (b) Stress-minus-control differences in relative P-site density across 20 coding sequence (CDS) bins. Within each gene, relative density is the fraction of eligible CDS P-sites in a bin multiplied by the annotated CDS length and divided by the number of eligible nucleotides in that bin. Red and blue indicate gains and losses, respectively; the color scale is capped at ±1.5. Outlines mark the bin with the largest density gain for each evaluable gene. Gray indicates unavailable values. (c) The same density differences shown as gene-specific profiles grouped by OXPHOS complex for nine genes with values in all 20 bins in every library across the three comparisons. Lines connect bin centers. In (b,c), genes required ≥20 eligible CDS P-sites in every library of the respective comparison. Differences were calculated from equally weighted library means; each condition comprised two, five, and three libraries for ER, inflammatory, and nutrient stress, respectively. See Table S5 for P-site offsets. Alt text: RNA and RPF fold changes vary by gene and stress condition. Significant positive ΔTE is shown for *MT-ND6* under inflammatory stress and for *MT-ND4L* and *MT-CO2* under nutrient stress. Heatmaps and gene-specific profiles show stress-associated gains and losses in P-site density at positions throughout mitochondrial coding sequences.

Next, to further characterize ribosome distribution patterns, we mapped RPF P-sites along each mitochondrial CDS and compared their relative densities across 20 bins (Fig. 2b). Gains and losses occurred at different positions within individual coding sequences, indicating that stress altered the distribution of footprints along the CDS. These changes were particularly apparent under nutrient stress, with increases near the CDS start in some genes and within internal regions in others. For example, *MT-ND4L* gained density near the start, whereas *MT-CO2* showed its largest gain farther within the CDS. The position of the largest gain also varied across stress conditions for the same gene: in *MT-ND4L*, it occurred near the CDS end under ER stress but near the start under nutrient stress. Together, these profiles show that mitochondrial footprint redistribution differed according to both the gene and the stress condition.

Given the region-specific gains and losses in P-site density, we next examined how the overall footprint distribution changed along each CDS. We quantified this change using Δpolarity, the stress-associated change in P-site-weighted mean CDS position; negative values indicate a shift toward the CDS start and positive values toward the end (Table S6). Despite differences in their local profiles, seven of ten evaluable genes showed a shift toward the CDS start under nutrient stress, including all three mitochondrial genes encoding complex IV subunits. In contrast, the direction varied among genes under ER and inflammatory stress. Gene-specific profiles further showed more pronounced changes in P-site density across the CDS under nutrient stress (Fig. 2c). The positions of these changes varied among genes, even within the same OXPHOS complex. Together, these results suggest that mitochondrial footprint responses to stress involve both changes in abundance and redistribution along coding sequences.

### Stress differentially reshapes ribosome footprints on nuclear and mitochondrial OXPHOS transcripts

Having established that cellular stress reshapes both the abundance and spatial positioning of mitoribosomal footprints (Fig. 2), we next examined how these organellar responses align with nuclear-encoded partners. Assembly of the OXPHOS machinery requires tight stoichiometric coupling between nDNA- and mtDNA-encoded subunits (Fig. 3a). We therefore systematically contrasted transcript abundance, translation efficiency and spatial footprint profiles between the two genetic compartments (Fig. 3b–f).

**Figure 3.**
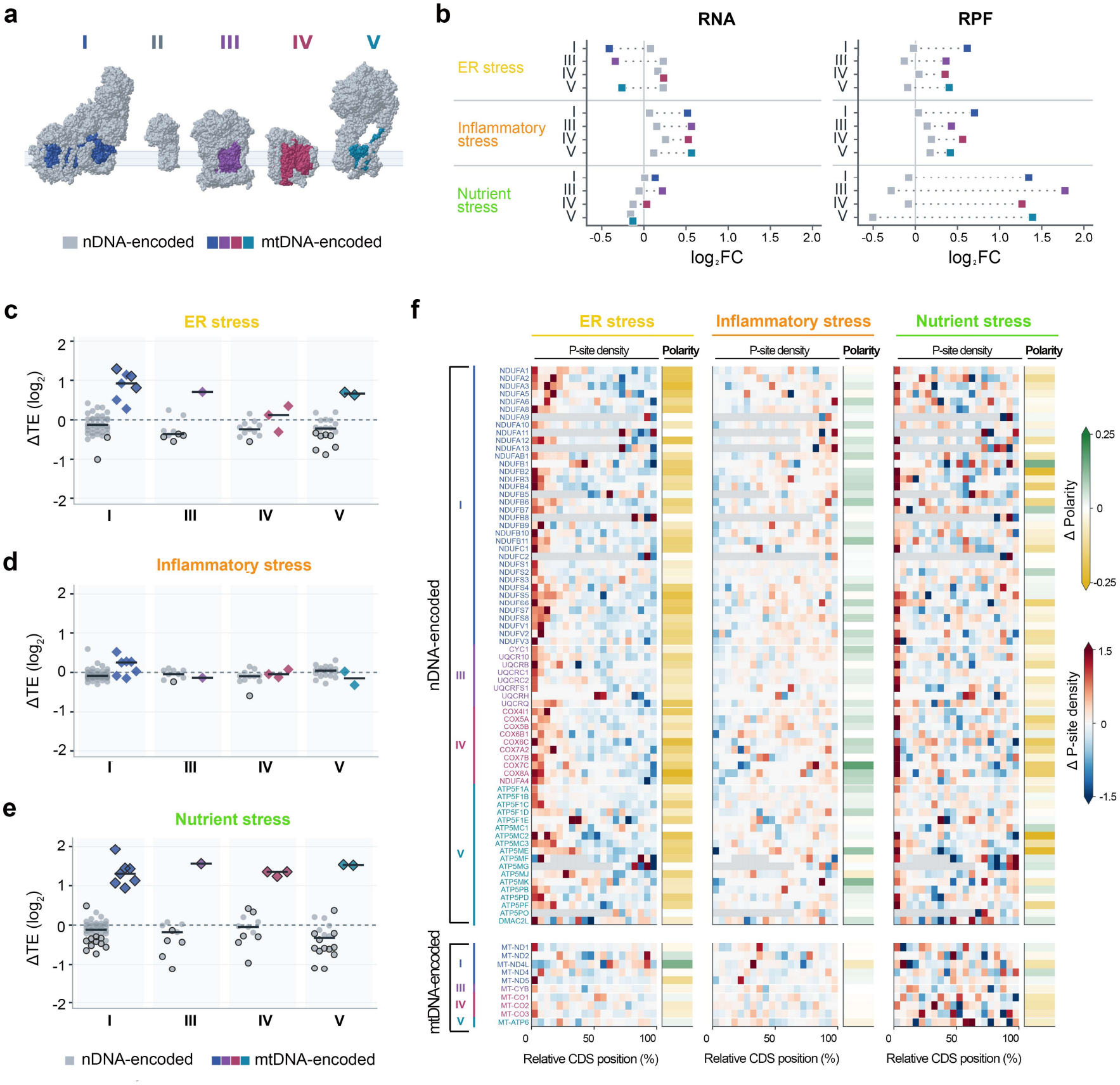
RNA-adjusted footprint responses and coding sequence distributions of nuclear and mitochondrial OXPHOS genes. (a) Structural models of complexes I–V (PDB 5XTH, 8GS8, and 8H9S; Guo et al. 2017; Du et al. 2023; Lai et al. 2023). Gray marks nuclear-encoded subunits, and colors distinguish mtDNA-encoded subunits by complex. The pale band represents the mitochondrial inner membrane. (b) Median RNA and ribosome-protected fragment (RPF) log₂ fold changes (stress/control) for 75 nuclear and 13 mitochondrial genes across complexes I, III, IV, and V. Dotted lines connect the two genomic groups within a complex. (c–e) Gene-level ΔTE for ER, inflammatory, and nutrient stress, respectively. Nuclear genes are circles and mtDNA genes are diamonds. Black bars show within-complex medians by origin. Black outlines mark significant gene-level interactions (two-sided Wald test, genome-wide Benjamini–Hochberg adjusted P < 0.05). For panels (b–e), library size factors were estimated using a common set of nuclear non-OXPHOS genes. This analysis uses genome-wide counts, whereas Fig. 2a uses chrM-remapped reads and chrM-based size factors. ΔTE is the RPF minus RNA log₂ fold change. (f) Stress-minus-control differences in within-gene relative P-site density across 20 coding sequence (CDS) bins (Table S7) and in polarity (Table S6) for 72 nuclear and ten mtDNA genes with ≥20 eligible CDS P-sites in every library. Red and blue indicate density gains and losses. Yellow and green indicate shifts toward the CDS start and end, respectively. Gray indicates bins without eligible positions. There were two, five, and three libraries per condition for ER, inflammatory, and nutrient stress, respectively. Alt text: Complex structures distinguish nuclear and mitochondrial subunits. Plots show the widest separation between the two genomic groups under nutrient stress, with positive mitochondrial ΔTE and predominantly negative nuclear ΔTE. Heatmaps show that P-site distributions nonetheless shift toward the CDS start for most genes in both groups under nutrient stress.

Such a quantitative comparison revealed a striking mitonuclear divergence under nutrient stress (Fig. 3b). Median RNA changes were relatively modest, whereas RPF abundance increased for mtDNA-encoded subunits and decreased for their nuclear-encoded partners across all four complexes. At the gene level, all 13 mtDNA-encoded genes showed significant positive ΔTE, while most nDNA-encoded genes displayed negative estimates. A moderate separation between the two genomic groups was also evident under ER stress. In contrast, inflammatory stress produced little separation between the two genomic groups, with ΔTE estimates generally close to zero (Fig. 3d).

We next extended the positional analysis to compare footprint redistribution along nuclear- and mitochondrial-encoded OXPHOS transcripts (Fig. 3f). Across the three stress conditions, inflammatory stimulation produced comparatively modest changes in local P-site density in both groups. Nuclear-encoded OXPHOS genes showed pronounced start-proximal gains under ER and nutrient stress, accompanied by predominantly negative Δpolarity values. This pattern was particularly widespread under ER stress, suggesting altered early translation elongation dynamics (Li et al. 2023). Mitochondrial genes showed more varied local patterns, with gains and losses across multiple CDS regions during nutrient stress. Nevertheless, Δpolarity was also negative for most evaluable mitochondrial genes under this condition (Fig. 3f; Table S6). Together, these findings indicate that, despite opposing changes in RNA-adjusted footprint abundance during nutrient stress, nuclear and mitochondrial OXPHOS transcripts shared a tendency toward the CDS start, with distinct local patterns of redistribution.

### Early mitochondrial footprint profiles and gene-group responses

Start-proximal enrichment of ribosome footprints can reflect changes in translation initiation or early elongation (Li et al. 2023; Szavits-Nossan and Ciandrini 2020). To investigate how stress reshaped footprint distribution beyond the CDS start, we examined start-aligned P-site profiles and gene-resolved patterns along mitochondrial OXPHOS coding sequences (Fig. 4a–g).

**Figure 4.**
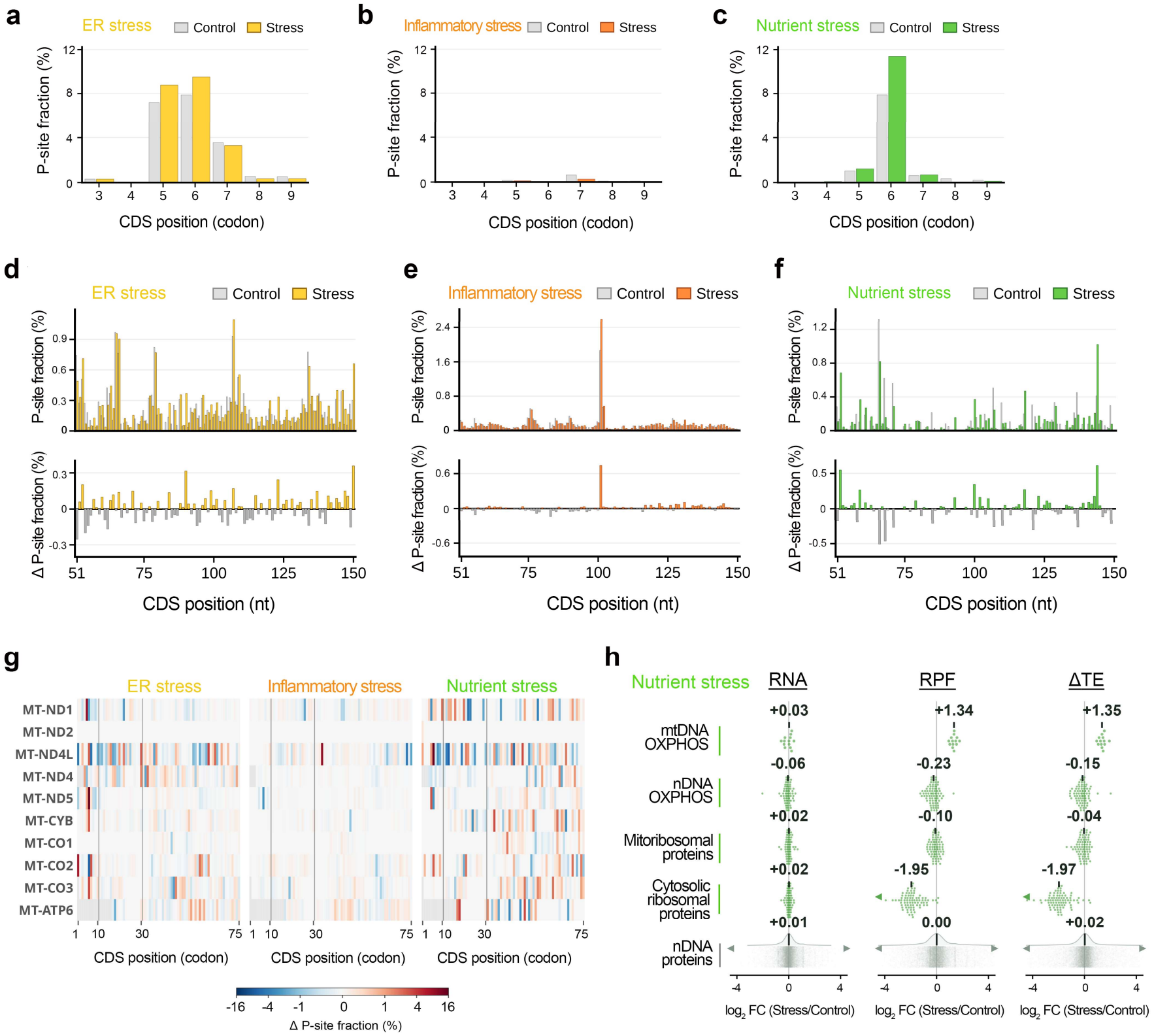
Mitochondrial P-site distributions and gene-group responses to nutrient stress. (a–c) Mean P-site fractions at coding sequence (CDS) codons 3–9 in seven shared mitochondrial genes under ER, inflammatory, and nutrient stress, respectively. Fractions use eligible full-CDS assignments as the denominator. (d–f) Mean P-site fractions at CDS nucleotides 51–150 (upper) and stress-minus-control differences in percentage points (lower), using eligible assignments from nucleotide 51 to the CDS end as the denominator. Profiles include 13, 12, and nine genes, respectively. (g) Stress-minus-control differences in P-site fractions across codons 1–75 in ten genes, in percentage points relative to eligible full-CDS assignments. Vertical lines separate codons 1–10, 11–30, and 31–75. Gray marks unavailable values. In (a–g), each condition comprises two, five, and three libraries for ER, inflammatory, and nutrient stress, respectively. (h) RNA and ribosome-protected fragment (RPF) log₂ fold changes and ΔTE under nutrient stress in HepG2 cells. Groups comprise 13 mtDNA OXPHOS genes, 83 nuclear OXPHOS genes, 80 mitoribosomal protein genes, 85 cytosolic ribosomal protein genes, and 15,684 measured nuclear protein-coding genes. The genome-wide poscounts model was used. The 83 nuclear OXPHOS genes are those eligible in this comparison; Fig. 3b–e includes 75 nuclear OXPHOS genes with finite estimates in all three comparisons. The all-nuclear group includes the nuclear groups shown separately. Each point is a gene. Black marks and labels indicate medians, and arrows mark values outside the displayed range. ΔTE is the RPF minus RNA log₂ fold change. Alt text: Early coding sequence profiles show a higher P-site fraction at codon 6 under nutrient stress. A heatmap shows that the locations of changes differ among mitochondrial genes. Under nutrient stress, mitochondrial OXPHOS genes have positive median RPF and ΔTE changes, whereas cytosolic ribosomal protein genes have negative medians despite small median RNA changes in both groups.

Consistent with our initial spatial observations, ER and nutrient stress induced a marked accumulation of ribosome footprints near codons 5–6 (Fig. 4a–c). Next, we expanded the positional analysis across wider coding windows to characterize features of the mtDNA-encoded OXPHOS translatome across the stress comparisons (Fig. 4d–f). Notably, in response to inflammation, ribosome footprint accumulation was concentrated at a localized downstream position (around nucleotide 101; Fig. 4e), which may reflect localized suppression of translation elongation. In contrast, ER and nutrient stress yielded broader footprint distributions extending farther into post-initiation coding regions (Fig. 4d,f), although ER stress showed discrete localized clustering. Gene-resolved analysis confirmed transcript-specific variability while showing that footprints under ER and nutrient stress generally remained broadly distributed across codons downstream of initiation (Fig. 4g).

To contextualize these positional shifts within the broader cellular response to nutrient stress, we assessed RNA and footprint changes across functional gene classes (Fig. 4h). Upon nutrient deprivation, RPF abundance increased selectively for mtDNA-encoded OXPHOS genes. In contrast, cytosolic ribosomal protein (RP) genes exhibited decreased RPF abundance, reflecting reduced translation. Meanwhile, nuclear-encoded OXPHOS and mitoribosomal protein genes showed only modest shifts in ribosome occupancy. Altogether, these findings suggest a selective shift in translation in response to nutrient deprivation, favoring ribosome engagement with mitochondrial OXPHOS transcripts while reducing engagement with cytosolic ribosomal protein transcripts.

## Discussion

Ribosome profiling has significantly advanced our understanding of translational regulation, yet organelle-specific dynamics—particularly within human mitochondria—remain less thoroughly characterized in conventional datasets. By systematically evaluating mitochondrial read recovery and footprint characteristics, we revisited public RNA-seq and Ribo-seq data to examine how cellular stress reshapes mitochondrial footprint profiles. Indeed, beyond annotated mRNA coding sequences, a substantial fraction of mitochondrial ribosome footprints was detected across the non-coding rRNA loci, *MT-RNR1* and *MT-RNR2*. Because OXPHOS complexes are assembled from subunits encoded by both the nuclear and mitochondrial genomes, their function relies on the coordinated expression of these two genetic systems. Our findings suggest that cellular stress dynamically reshapes this mitonuclear balance. Nuclear OXPHOS transcripts showed a shift in footprints toward the beginning of their coding sequences during ER and nutrient stress, possibly reflecting slower early elongation. Mitochondrial OXPHOS transcripts also showed increased footprint abundance relative to RNA and redistribution along their coding sequences during nutrient deprivation. Despite modest median changes in RNA abundance, nutrient deprivation increased the translation efficiency of mitochondrial OXPHOS genes but decreased it in most nuclear OXPHOS genes. Together, these findings suggest a selective translational response that may contribute to mitochondrial adaptation to metabolic stress.

The synthesis of OXPHOS subunits requires coordination between cytosolic and mitochondrial translation. Soto et al. (2022) reported that the average synthesis levels of nuclear and mitochondrial subunits were correlated across respiratory complexes in human cells. Our results extend this question to stress conditions and suggest that the relationship between the two genomes can change during nutrient deprivation. While mitochondrial OXPHOS transcripts showed increased translation efficiency, cytosolic ribosomal protein transcripts showed a marked decrease. A similar distinction between the two translation systems was reported by Johnson et al. (2014), who observed increased mitochondrial protein synthesis and decreased cytosolic protein synthesis after prolonged amino acid starvation. Although the experimental conditions and measurements differ, these observations support the possibility that mitochondrial translation is regulated differently from cytosolic translation during nutrient limitation.

The distribution of footprints along coding sequences provides another view of these responses. Rocaglamide A, for example, was shown to alter ribosome distribution during early elongation, revealing an effect that was not apparent from gene-level footprint abundance alone (Li et al. 2023). In our analysis, nuclear OXPHOS transcripts showed increased footprint density near the beginning of their coding sequences during ER and nutrient stress. This pattern may reflect altered early elongation, although changes in initiation could also contribute. Mitochondrial transcripts showed changes across different parts of their coding sequences. Under nutrient deprivation, *MT-ND4L* gained footprint density near the beginning, whereas the largest local gain in *MT-CO2* occurred farther downstream. Thus, even when translation efficiency changes in the same direction, the positions at which footprints are redistributed can differ between transcripts.

The prominent signal in mitochondrial rRNA regions also suggests that stress-associated changes extend beyond the annotated OXPHOS transcripts. In all three comparisons, the largest coverage changes occurred within *MT-RNR2*, although their direction and location differed. Mitochondrial rRNA regions contain sequences associated with bioactive peptides: Humanin was originally identified as a neuroprotective peptide (Hashimoto et al. 2001), and MOTS-c was subsequently identified within the 12S rRNA region as a regulator of metabolic homeostasis (Lee et al. 2015). The Humanin sequence is associated with *MT-RNR2*, whereas the MOTS-c sequence is within *MT-RNR1*. These peptides have also been discussed in the context of mitochondrial stress signaling and communication with the nucleus (Kim and Lee 2024). Whether the signals observed here are related to their expression remains to be determined. More broadly, combining mitochondrial ribosome profiling with direct measurements of protein synthesis and peptide expression could help clarify how mitochondrial translation contributes to cellular adaptation to stress.

## Data availability

Raw sequencing data are available from the Sequence Read Archive under the accessions in Tables S1 and S2. The three studies used for mitochondrial profiling are SRP053402 (tunicamycin), SRP386079 (LPS) and SRP530258 (amino acid deprivation). Tables S1 and S2 provide dataset selection and genome alignment records; Table S3 reports nuclear MitoCarta comparisons; Table S4 provides mitochondrial remapping records; and Table S5 lists P-site assignment classes and offsets. Tables S6 and S7 provide gene-level polarity and 20-bin positional data for the OXPHOS comparison. The complete statistical results for the nine primary comparisons and the models reported in Figures 2–4 are available to editors and reviewers through a <u>private Figshare link</u>. The analysis code is available at https://github.com/kyung032/kkh16-mito-translatome under the MIT License.

## Acknowledgments

The author thanks the investigators who generated and deposited the sequencing datasets used in this study. ChatGPT (OpenAI, GPT-6) assisted with manuscript language editing and with parts of the analysis and plotting code. The author reviewed the output and takes responsibility for the manuscript.

## Author contributions

K.H.K. conceived and designed the study, curated the public datasets, performed the analyses, prepared the figures and wrote the manuscript.

## Supplementary table legends

Table S1. Dataset selection, preprocessing records, and run-level quality control for 19 candidate stress–control comparisons. The 200 comparison–run entries represent 196 distinct sequencing runs.

Table S2. Sequencing and genome alignment metrics for 106 distinct runs across nine primary comparisons. Shared PC3 control runs are listed once and apply to both the rapamycin and PP242 comparisons.

Table S3. Differences in median ΔTE between nuclear MitoCarta and other nuclear protein-coding genes across nine primary comparisons. Estimates are shown for all eligible genes, genes shared across all nine comparisons, and abundance-matched backgrounds.

Table S4. Run-level preprocessing, SILVA filtering, and genome remapping for 22 RNA-seq and 24 Ribo-seq runs from the three mitochondrial comparisons.

Table S5. Accepted mitochondrial P-site offset classes by stress comparison, CIGAR class, query length, and aligned reference span. Offsets are measured from the aligned molecular 3′ end.

Table S6. Stress-minus-control changes in CDS polarity for 72 nuclear and ten mitochondrial OXPHOS genes. Negative values indicate shifts toward the CDS start.

Table S7. Relative P-site densities and stress-minus-control differences for 20 CDS bins per gene and comparison, with the eligible nucleotide count and masking status for each bin.

